# Proteome-wide analysis identifies protein sequence and structural features associated with protein secretion

**DOI:** 10.64898/2026.12.10.772793

**Authors:** Takahiro Hioki, Kentaro Haga, Kotaro Tsuboyama

## Abstract

**Background:** Bacterial protein secretion is an important platform for producing industrial enzymes and other useful proteins. In addition to signal peptides, properties of mature domain also influence protein secretion efficiency, but the sequence and structural features associated with secretion remain incompletely understood. We investigated these features through proteome-wide comparisons of *Bacillus subtilis* and *Escherichia coli*.

**Results:** We compared sequence features and predicted structures of 4,712 sequences, comprising the predicted mature domains of putative Sec-dependent secretory proteins and sequences from putative cytoplasmic proteins. In both species, secretory mature domains had lower α-helix content and higher β-strand and coil content. They also exhibited terminal asymmetry, with greater solvent exposure and lower local structural prediction confidence near the N-terminus, and the opposite pattern near the C-terminus. Hydrophobicity was lower throughout the mature domains, including on exposed surfaces and in buried cores. Their cores contained fewer branched aliphatic (V/I/L) residues and higher proportions of polar uncharged (S/T/N/Q) and hydrophobic aromatic (F/W/Y) residues. Despite their lower core hydrophobicity, secretory mature domains exhibited higher geometric packing scores, which were negatively associated with core branched aliphatic content. These features were shared by both species but more pronounced in *B. subtilis*. To assess their practical relevance, we selected *B. subtilis* cytoplasmic proteins with either secretory-like or typical cytoplasmic features and expressed them using a common signal peptide and expression system. Culture supernatants showed additional bands of the expected size for 4 of 12 secretory-like candidates, compared with 0 of 12 cytoplasmic-reference candidates and 8 of 10 secretory-reference proteins.

**Conclusions:** Secretory mature domains combine terminal asymmetry, lower hydrophobicity, distinctive core composition, and favorable geometric packing in predicted structures. These findings provide a framework for understanding the contributions of mature domains to bacterial protein secretion and suggest that sequence- and structure-guided selection may enrich for candidates suitable for secretory production.

## Background

Bacterial protein secretion is an important platform for producing industrial enzymes and other valuable proteins. In the Sec pathway, a major route of protein translocation, secretory proteins are synthesized as precursors bearing an N-terminal signal peptide. Following translocation across the cytoplasmic membrane through the SecA/SecYEG translocase, the signal peptide is cleaved, releasing the mature domain[1,2]. *B. subtilis* is a major industrial host with high secretion capacity and is widely used for protein production, including the production of heterologous proteins[3]. However, secretory productivity varies markedly among target proteins: some, including industrial enzymes, achieve gram-per-liter yields, whereas others, including certain heterologous proteins, remain at milligram-per-liter levels or below[3–6]. These differences can be partly explained by degradation by host proteases[7,8], requirements for disulfide bond formation[9], misfolding[10], and host toxicity[11]. Nevertheless, the mature-domain sequence and structural features associated with suitability for secretion remain incompletely understood[12].

Studies addressing this question by focusing on the mature domain itself have primarily examined the Sec-dependent secretome of *E. coli*. Proteome-wide studies in *E. coli* have shown that secretory and cytoplasmic proteins can be distinguished using mature-domain sequences alone and that secretory mature domains exhibit greater disorder, lower hydrophobicity, a predominance of β-folds, and higher contact order[13,14]. Biochemical studies of model proteins have further linked secretion to slower folding and the formation of long-lived, loosely structured folding intermediates[15,16]. Arg has also been shown to strongly delay preprotein translocation through SecA/SecYEG, whereas Lys traverses the translocase more readily through deprotonation[17]. Consistent with this finding, elevated Lys/Arg ratios have been observed in Sec substrates from multiple species, including *E. coli* and *B. subtilis*[17]. Together, these findings support the possibility that naturally secretory proteins have accumulated secretion-associated sequence and structural features within their mature domains.

Nevertheless, a comprehensive understanding of the properties that characterize secretory mature domains is still lacking. First, many previous studies have focused on *E. coli*[13,14]. In the Gram-positive bacterium *B. subtilis*, a major industrial host for secretory protein production, sequence and structural features across entire mature domains have not been extensively examined beyond limited sequence-level observations. Although a sequence-based classifier trained on *E. coli* data retained some predictive performance across diverse species, including Gram-positive bacteria[13], the extent to which other mature-domain features are shared across species remains unclear. Second, although previous studies have examined amino acid composition and the positional distribution of disorder in mature domains[14], few have systematically compared three-dimensional structural features encompassing both local structural properties and protein interiors.

As suggested by previous studies, naturally secretory proteins are likely to have accumulated secretion-associated sequence and structural features in their mature domains through evolution. However, the observed features may reflect not only suitability for secretion but also functional requirements and adaptation to the post-secretion environment. In *E. coli*, which has an outer membrane, many soluble proteins translocated through the Sec pathway remain in the periplasm[14]. In *B. subtilis*, which lacks an outer membrane, many such proteins are released more directly into the extracellular environment[18,19]. Comparing these species may therefore reveal both shared features of secretory mature domains and host-dependent differences in how these features are manifested.

Here, we performed a proteome-wide comparison of high-confidence predicted Sec-dependent secretory proteins and cytoplasmic proteins from *B. subtilis* and *E. coli*. We analyzed sequence features and predicted structures of secretory mature domains and cytoplasmic protein sequences. In addition to full-length amino acid composition and secondary structure, we analyzed terminal regions, residue exposure, core composition, and packing to identify sequence and structural features shared by secretory mature domains and determine how these features differ between the two species. We further integrated features showing clear differences between secretory and cytoplasmic proteins to select candidates for evaluation in a common secretory expression system. This approach allowed us to examine the relationship between mature-domain features and suitability for secretory expression, as well as the potential utility of these features in selecting candidates for secretory production.

## Methods

### Proteome retrieval and construction of secretory and cytoplasmic datasets

Proteome sequences for *B. subtilis* strain 168 and *E. coli* strain K-12 were retrieved from UniProt on December 10, 2025[20]. The corresponding proteome IDs were UP000001570 (4,288 proteins) and UP000000625 (4,402 proteins), respectively.

Each protein sequence was analyzed using SignalP 6.0[21] with Organism set to Other and Model mode set to Slow. For sequences predicted to contain a signal peptide, the mature-domain sequence was obtained by removing the signal peptide at the predicted cleavage site. Only sequences classified as OTHER by SignalP were subjected to initiator methionine excision prediction using TermiNator[22]. When initiator methionine excision was predicted, the corresponding N-terminal methionine was removed from the sequence. TermiNator was run with the Organism set to Eubacteria, the type of gene expression set to “Intrinsic, chromosome-encoded gene”, and LPR cleavage set to No. The resulting sequences were clustered separately for B. subtilis and E. coli at 95% sequence identity using CD-HIT v4.8.1[23]. Transmembrane regions in these sequences were predicted using DeepTMHMM v1.0.44[24]. Non-membrane proteins with sequence lengths of 100–600 residues were retained and reclustered within each species at 90% sequence identity. Sequences containing characters other than the 20 standard amino acids were excluded. The secretory (Sec) groups comprised sequences with a SignalP probability of at least 0.9 for the Sec/SPI class (Sec-dependent secretion with cleavage by signal peptidase I) and a cleavage-site probability (Cs pos Pr) of at least 0.8. Only sequences classified as GLOB or SP by DeepTMHMM were included in these groups. The cytoplasmic (Cyt) groups comprised sequences with a SignalP OTHER probability of at least 0.9 and a DeepTMHMM classification of GLOB. Thus, the analyzed sequences represented predicted signal-peptide-cleaved mature domains for the Sec groups and cytoplasmic protein sequences with predicted initiator methionine removal, where applicable, for the Cyt groups.

Structures of the resulting sequences were predicted using ColabFold v1.5.2[25,26] with five recycles and relaxation enabled. Only sequences with a mean predicted Local Distance Difference Test (pLDDT) score of at least 70.0 across the entire sequence were retained for subsequent analyses. The final dataset comprised 4,712 sequences from 85 *B. subtilis* secretory proteins (BsSec), 2,251 *B. subtilis* cytoplasmic proteins (BsCyt), 185 *E. coli* secretory proteins (EcSec), and 2,191 *E. coli* cytoplasmic proteins (EcCyt).

Secondary-structure-matched subsets were generated for *B. subtilis* to assess the influence of secondary-structure composition on the observed group differences. Mean fractions of the three secondary-structure categories were calculated separately for BsSec and BsCyt, and the Euclidean distance between each protein’s secondary-structure composition and the mean composition of the comparison group was calculated. The 20 BsSec sequences closest to the mean secondary-structure composition of BsCyt were designated BsSec-SS20, and the 200 BsCyt sequences closest to the mean secondary-structure composition of BsSec were designated BsCyt-SS200. The subset sizes were selected to retain as many sequences as possible while maintaining an adequate degree of matching.

Protein-level sequence and structural features for all 4,712 sequences, together with their definitions, are provided in Additional file 1.

### Structural feature extraction and region-wise analysis

The analyzed sequences were matched to their corresponding predicted structure PDB files for analysis. Secondary structures were assigned using mkdssp through the Biopython DSSP interface[27]. DSSP assignments H, G, and I were classified as helix; E and B as β-strand; and all remaining assignments as coil. Per-residue pLDDT values were obtained from the B-factor field of the C α atom. Per-residue solvent-accessible surface area (SASA) was calculated using calcBioPDB in FreeSASA 2.2.1 with default parameters[28]. SASA was calculated for the entire residue, including both backbone and side-chain atoms. Relative solvent accessibility (RSA) was obtained by normalizing each residue’s SASA to the maximum SASA for the corresponding amino acid, using the empirical maximum SASA values reported by Tien et al[29].

The N-terminal 5 and 50 residues of each sequence were designated N5 and N50, respectively; the C-terminal 5 and 50 residues were designated C5 and C50, respectively; and the central 50 residues were designated mid. The fractions of helix, β-strand, and coil, together with mean pLDDT and mean RSA, were calculated for the entire analyzed sequence (Full) and for each region.

Predicted structures shown in Figs. 2c and 3d were visualized using BIOVIA Discovery Studio 2022 (Dassault Systèmes, Vélizy-Villacoublay, France).

### Hydrophobicity and amino acid composition analyses

Full-length sequence hydrophobicity was calculated as the grand average of hydropathy (GRAVY) using the Kyte–Doolittle scale[30]. Positive and negative Kyte–Doolittle contributions were calculated separately by summing the Kyte–Doolittle values of residues with positive and negative values, respectively, and dividing each sum by the sequence length. Residues with RSA < 10% in the predicted structures were defined as core residues, whereas those with RSA ≥ 50% were defined as surface residues. Core GRAVY was calculated as the mean Kyte–Doolittle value of the core residues. Relative hydrophobic surface area (RHSA) was calculated as the ratio of the summed SASA of hydrophobic residues (A, V, I, L, M, F, W, and Y) to the summed SASA of all residues.

The fractions of each of the 20 amino acids and of the defined amino acid classes were calculated for the full sequence, surface, and core. Amino acid classes were defined as follows: hydrophobic, A/V/I/L/M/F/W/Y; hydrophobic aliphatic, A/V/I/L/M; branched aliphatic, V/I/L; hydrophobic aromatic, F/W/Y; polar uncharged, S/T/N/Q; small, A/G/S/T; charged, K/R/D/E; positive, K/R; and negative, D/E. Core-related features were treated as missing when fewer than 10 core residues were present.

### Assessment of geometric packing

The pack and holes scores calculated using score_monomeric_designs[31,32] were used to evaluate geometric packing in the predicted structures[33,34]. The pack score, calculated using the Rosetta PackStat filter, was used as the primary measure of internal packing, with higher values indicating more favorable packing. The holes score, based on the Rosetta Holes filter, was used as a complementary measure of internal voids or underpacking, with higher values indicating greater internal voids or underpacking.

### Statistical analyses

Groups were compared using two-sided Mann–Whitney U tests. Effect sizes for comparisons between the Sec and Cyt groups were calculated as Cliff’s delta, with positive values indicating higher values in the Sec group. Multiple testing was controlled using the Benjamini–Hochberg false discovery rate procedure, and adjusted p values were reported as q values. Correction was applied within each set of comparisons defined for a figure or analysis panel, with each set treated as a single test family.

To assess the features associated with pack and holes scores, multivariable linear regression analyses were performed separately for *B. subtilis* and *E. coli*. Continuous variables were z-standardized within each analysis dataset, and Sec/Cyt class was coded as a binary variable (Sec = 1, Cyt = 0). Models were fitted using ordinary least squares, and regression coefficients, 95% confidence intervals, and p values were calculated using HC3 heteroskedasticity-robust covariance estimates. Models with pack or holes score as the response variable included Sec/Cyt class, core branched aliphatic fraction, core hydrophobic aromatic fraction, core polar uncharged fraction, sequence length, full-length mean pLDDT, full-length helix fraction, and full-length β-strand fraction as explanatory variables.

Associations of individual core amino acids with pack or holes scores were assessed using separate regression models for each of the 20 amino acids. In addition to the core fraction of the amino acid of interest, each model included Sec/Cyt class, sequence length, full-length mean pLDDT, full-length helix fraction, and full-length β-strand fraction as covariates.

The proportions of candidates classified as “Expressed” in the Sec-oriented and Cyt-reference groups were compared using a two-sided Fisher’s exact test.

### Candidate selection for experimental assessment

BsCyt candidates were selected using seven feature axes: (1) full-length helix and β-strand fractions; (2) N5 RSA and N5 pLDDT; (3) C5 RSA and C5 pLDDT; (4) full-length GRAVY and branched aliphatic fraction; (5) full-length polar uncharged fraction; (6) core hydrophobic aromatic fraction; and (7) pack score. Each feature was linearly transformed so that the BsCyt median mapped to 0 and the BsSec median mapped to 1, with values below 0 and above 1 clipped to 0 and 1, respectively. For axes containing multiple features, the transformed values were averaged within each axis. The seven axis scores were then averaged with equal weights to obtain the directional Sec score (SSec), which represented the strength of Sec-like features.

To assess how closely each candidate resembled the typical BsCyt or BsSec profile, the absolute deviation of each feature from the reference-group median was normalized by the corresponding group’s interquartile range. These values were averaged within each axis and then across the seven axes to calculate the Cyt-reference distance (DCyt) and Sec-reference distance (DSec). Smaller DCyt and DSec values indicated greater proximity to the median profiles of BsCyt and BsSec, respectively.

BsCyt proteins were eligible for selection if they had a sequence length of 100–200 residues, a core residue fraction of at least 0.20, and an RHSA of no more than 0.32. For the Sec-oriented group, the 12 highest-ranking eligible sequences were selected in descending order of SSec, with ties resolved in favor of lower DSec values. For the Cyt-reference group, the candidate pool was defined as the bottom 25% of SSec values across the entire BsCyt dataset. Eligible sequences within this pool were ranked in ascending order of DCyt, and the 12 highest-ranking candidates were selected, with ties resolved in favor of lower SSec values.

For the BsSec reference group, sequences with mature-domain lengths of 100–200 residues were retained, and those classified by PSORTb[35] as CytoplasmicMembrane or Cellwall were excluded. Ten sequences were randomly selected from the remaining pool. Candidate IDs and BsCyt selection scores are provided in Additional file 2.

### Bacterial strains and expression plasmids

The strains, plasmids, and primers used in this study are listed in Supplementary Tables S1-S3, respectively (Additional file 3). Secretory expression was evaluated using *B. subtilis* Dpr9Δ*sigF*, which was generated by replacing the *sigF* gene in strain Dpr9 with a spectinomycin resistance cassette (Additional file 3: Supplementary Methods). Dpr9 is derived from strain 168 and carries disruptions in nine protease genes[8,36]. Because *B. subtilis* has multiple extracellular protease activities, this strain was used to reduce the effects of post-secretion degradation and focus the evaluation on secretory expression rather than protease resistance.

DNA sequences encoding the selected candidate proteins were codon-optimized for *B. subtilis* and synthesized using the IDT eBlocks service. Each synthetic gene was inserted into a pHY300PLK-derived high-expression vector carrying the same *spoVG* promoter, consensus Shine-Dalgarno sequence, and *egl-237* secretion signal[37]. Details of vector construction are provided in Supplementary Methods (Additional file 3). The synthetic DNA sequence and corresponding amino acid sequence for each construct are provided in Additional file 2.

### Evaluation of secretory expression

Each expression plasmid was introduced into *B. subtilis* Dpr9Δ*sigF* by protoplast transformation[38], and transformants were selected on DM3 medium containing 50 μg/mL tetracycline. Seed cultures were grown in 0.5 mL LB medium containing 10 μg/mL tetracycline in 96-well deep-well plates (STEM, P96D07N) at 30 °C and 1,500 rpm for 18 h. A 30 μL aliquot of each seed culture was inoculated into 0.8 mL 2×L-Mal medium containing 10 μg/mL tetracycline, followed by cultivation at 30 °C and 1,500 rpm for 72 h. A DWMax M/BR-034P shaker (TAITEC) was used for cultivation. Each construct was evaluated in two independent biological replicates (n = 2). Cells were removed by centrifugation, and the culture supernatants were collected. A strain carrying the empty vector (pHY300PLK) served as the control. Medium compositions are provided in Supplementary Methods (Additional file 3).

SDS-PAGE was performed according to Laemmli[39]. Culture supernatants were mixed with an equal volume of 2× Laemmli sample buffer containing 100 mM dithiothreitol and heated at 100 °C for 3 min. A 6 μL aliquot of each mixture was separated on an Any kD Mini-PROTEAN TGX Stain-Free gel (Bio-Rad), followed by staining with Bio-Safe Coomassie G-250 Stain (Bio-Rad). Gels were imaged using a ChemiDoc MP Imaging System (Bio-Rad). Precision Plus Protein Unstained Standards (Bio-Rad) were used as molecular-weight markers, with 3 μL loaded per lane.

Bands near the molecular weight predicted from the candidate protein sequence were compared with those in the empty-vector control. Constructs showing a distinct additional band were classified as “Expressed”, and all other constructs were classified as “Not detected”. Weak increases in band intensity, additional bands that could not be clearly distinguished from the host-cell-protein background, and additional bands substantially displaced from the predicted molecular weight were classified as “Not detected”. Each replicate was scored separately, and the classifications agreed for all constructs.

## Results

### Secretory mature domains had lower α-helix and higher β-strand and coil fractions

We constructed datasets of sequences derived from high-confidence predicted Sec/SPI secretory proteins and predicted cytoplasmic proteins from the *B. subtilis* and *E. coli* proteomes by combining signal peptide prediction, membrane protein exclusion, sequence-length restrictions, redundancy reduction, and predicted-structure quality filtering (Fig. 1a). For the secretory (Sec) groups, signal peptides were removed at the predicted cleavage sites, whereas for the cytoplasmic (Cyt) groups, predicted initiator methionine excision was applied where applicable. The final datasets comprised 4,712 sequences from 85 *B. subtilis* secretory proteins (BsSec), 2,251 *B. subtilis* cytoplasmic proteins (BsCyt), 185 *E. coli* secretory proteins (EcSec), and 2,191 *E. coli* cytoplasmic proteins (EcCyt). For *B. subtilis*, we additionally defined a Sec subset with a secondary-structure composition resembling that of the Cyt group (BsSec-SS20) and a Cyt subset resembling the Sec group (BsCyt-SS200) to distinguish the contribution of secondary-structure composition in subsequent analyses (Additional file 4: Fig. S1). The lengths of the analyzed sequences were broadly comparable between the Sec and Cyt groups in *B. subtilis*, whereas Sec sequences were slightly shorter than Cyt sequences in *E. coli* (Fig. 1b). Comparison of overall secondary-structure composition showed that the Sec groups had lower helix fractions and higher β-strand and coil fractions in both species (Fig. 1c). Thus, the lower helix content and higher β-strand and coil contents previously reported for the *E. coli* secretome[14] were also observed in *B. subtilis* secretory mature domains.

**Figure 1:**
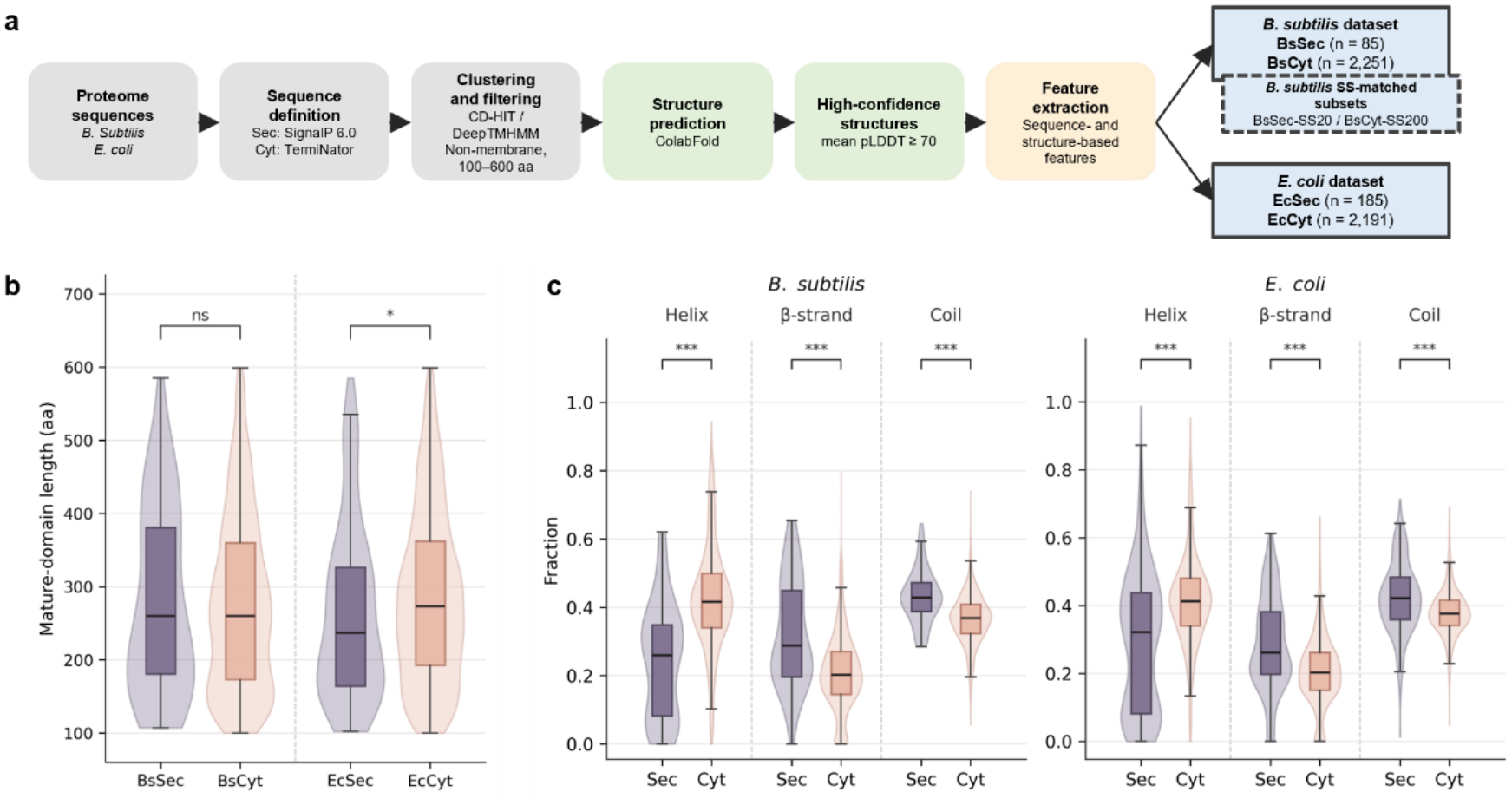
Dataset construction and global secondary-structure biases in secretory mature domains. (a) Workflow for dataset construction and feature extraction. Putative secretory and cytoplasmic proteins were identified based on the Sec/SPI and OTHER classifications of SignalP 6.0, respectively. Signal peptides were removed to define Sec mature domains, whereas predicted initiator methionine excision was applied to Cyt sequences using TermiNator where applicable. After clustering and filtering with CD-HIT and DeepTMHMM, non-membrane sequences of 100– 600 aa were subjected to ColabFold structure prediction, retaining only those with a mean pLDDT ≥ 70. The final datasets comprised sequences from *B. subtilis* (BsSec, n = 85; BsCyt, n = 2,251) and *E. coli* (EcSec, n = 185; EcCyt, n = 2,191). Secondary-structure-matched *B. subtilis* subsets were also defined (BsSec-SS20 and BsCyt-SS200). (b) Length distributions of the analyzed sequences in the four main datasets. Violin plots show the overall distributions, and overlaid boxplots indicate the median and interquartile range. (c) Full-length secondary-structure compositions of the Sec and Cyt groups. Helix, β-strand, and coil fractions are shown as violin plots with overlaid boxplots. Significance labels are based on q values after Benjamini–Hochberg correction (ns, not significant; *q < 0.05; **q < 0.01; ***q < 0.001).

### Secretory mature domains exhibited opposing N- and C-terminal biases in solvent exposure and structural prediction confidence

We next examined how structural differences between secretory and cytoplasmic proteins varied along the analyzed sequences. In addition to secondary-structure composition, we analyzed pLDDT, a measure of local confidence in predicted structures[26,40], and relative solvent accessibility (RSA), which indicates the extent to which each residue is exposed to solvent. We quantified differences between the Sec and Cyt groups using Cliff’s delta for the N-terminal 5 residues (N5), N-terminal 50 residues (N50), central region (mid), C-terminal 50 residues (C50), and C-terminal 5 residues (C5) (Fig. 2a, b). In both species, the Sec groups had lower helix fractions across much of the analyzed sequences. The β-strand fraction was not elevated in N5 but was higher from the central region toward the C-terminus, particularly in C50 of BsSec. The coil fraction was higher toward the N-terminus but lower in C5.

**Figure 2:**
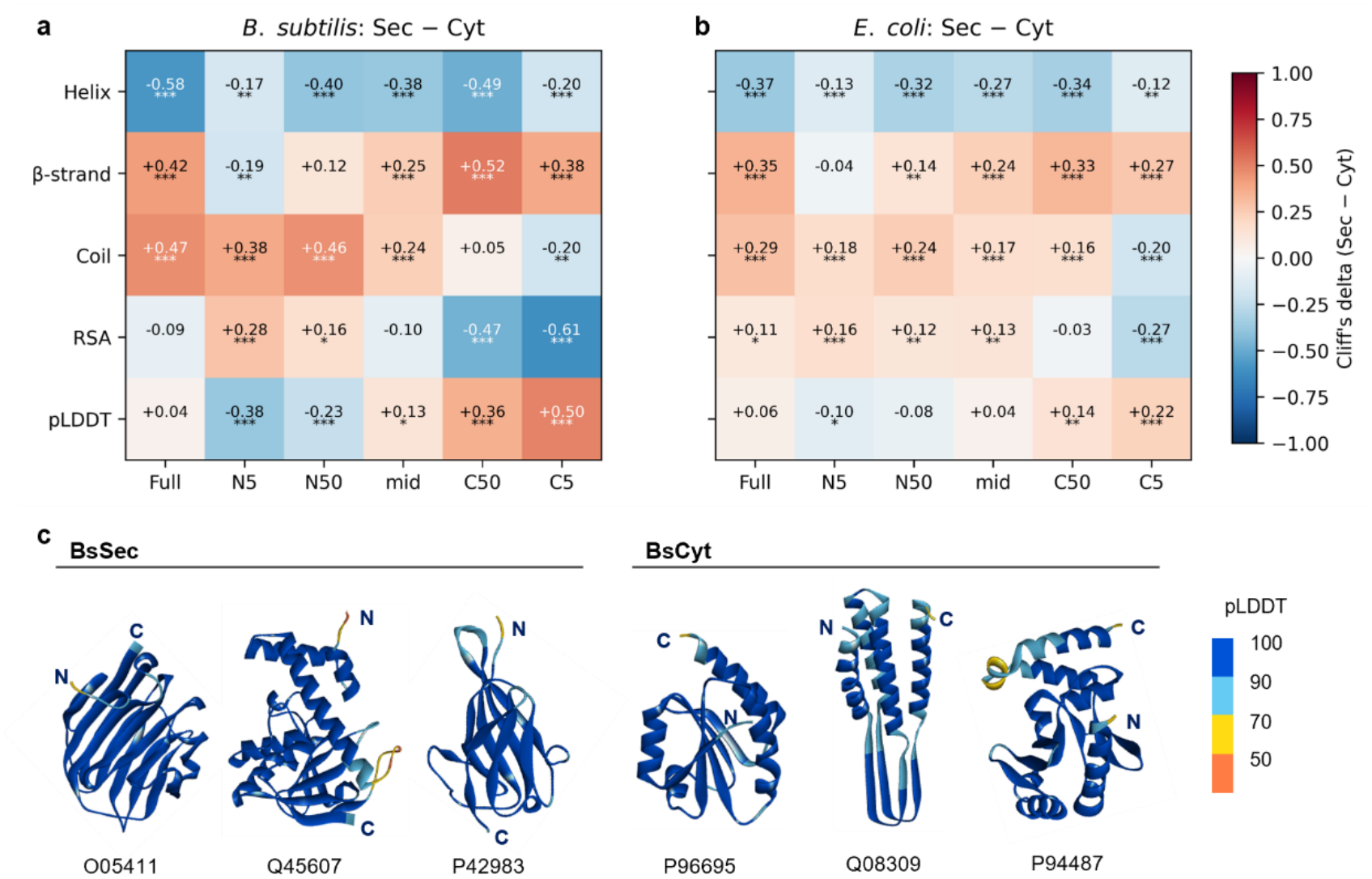
Regional structural biases and terminal asymmetry in secretory mature domains. (a, b) Heatmaps show effect sizes (Cliff’s delta) for helix, β-strand, and coil fractions, mean residue relative solvent accessibility (RSA), and mean pLDDT in comparisons between the Sec and Cyt groups in *B. subtilis* (a) and *E. coli* (b). RSA represents the fraction of a residue’s solvent-accessible surface area relative to its amino-acid-specific maximum; higher RSA indicates greater solvent exposure. Full, N5, N50, mid, C50, and C5 denote the full sequence, N-terminal 5 residues, N-terminal 50 residues, central 50 residues, C-terminal 50 residues, and C-terminal 5 residues, respectively. Red and blue indicate higher and lower values in Sec relative to Cyt, respectively. Cell annotations show Cliff’s delta and statistical significance based on two-sided Mann–Whitney U tests followed by Benjamini–Hochberg correction across the comparisons shown in the figure (*q < 0.05; **q < 0.01; ***q < 0.001). (c) Representative predicted structures of BsSec (left) and BsCyt (right), with three examples from each group. Proteins were selected based on the proximity of their mean N5 and C5 pLDDT and RSA values to the corresponding group medians. Structures are shown in cartoon representation and colored according to per-residue pLDDT (dark blue, >90; light blue, 70–90; yellow, 50–70; orange, <50). N and C indicate the N- and C-termini of the modeled protein chains, respectively.

Both pLDDT and solvent exposure showed clear positional dependence. Relative to the Cyt groups, the Sec groups had lower pLDDT and greater exposure toward the N-terminus but higher pLDDT and lower solvent exposure toward the C-terminus, indicating that the direction of the group difference reversed between the two termini (Fig. 2a, b). By contrast, full-length mean pLDDT showed no clear difference between the Sec and Cyt groups. To examine differences between the N- and C-termini within individual proteins, we calculated the differences in mean pLDDT and mean RSA between C5 and N5 (C5 − N5) for each sequence. In the Sec groups, C5 tended to have higher pLDDT and lower RSA than N5, whereas the Cyt groups showed the opposite tendencies (Fig. S2a). This pattern was particularly pronounced in *B. subtilis* and was also observed in the same direction in *E. coli*. The terminal differences were largely retained in the secondary-structure-matched subsets (Fig. S2b), indicating that they could not be explained solely by differences in global secondary-structure composition. Representative predicted structures are shown for proteins from each *B. subtilis* group whose N5 and C5 pLDDT and RSA values were close to the corresponding group medians (Fig. 2c).

### Secretory mature domains had lower hydrophobicity and distinct amino acid compositions at the surface and in the buried core

We next examined hydrophobicity and amino acid composition in relation to protein secretion. The grand average of hydropathy (GRAVY), a measure of overall sequence hydrophobicity, was lower in the Sec groups in both *B. subtilis* and *E. coli* (Fig. 3a). Decomposition of the difference in mean GRAVY between groups into positive (hydrophobic) and negative (hydrophilic) contributions on the Kyte–Doolittle scale showed that reduced positive contributions were the main determinant in both species (Fig. S3a–c). Thus, the lower hydrophobicity of the Sec groups primarily reflected a lower abundance and/or lower average hydrophobicity of hydrophobic residues, rather than changes in hydrophilic residues. Analysis of the predicted structures likewise showed that both the fraction of solvent-accessible surface area contributed by hydrophobic residues (RHSA) and the mean hydrophobicity of buried residues (core GRAVY) were lower in the Sec groups (Fig. 3b, Fig. S3d, e). Thus, the lower hydrophobicity of secretory mature domains was not restricted to solvent-exposed surfaces but extended to buried cores.

**Figure 3:**
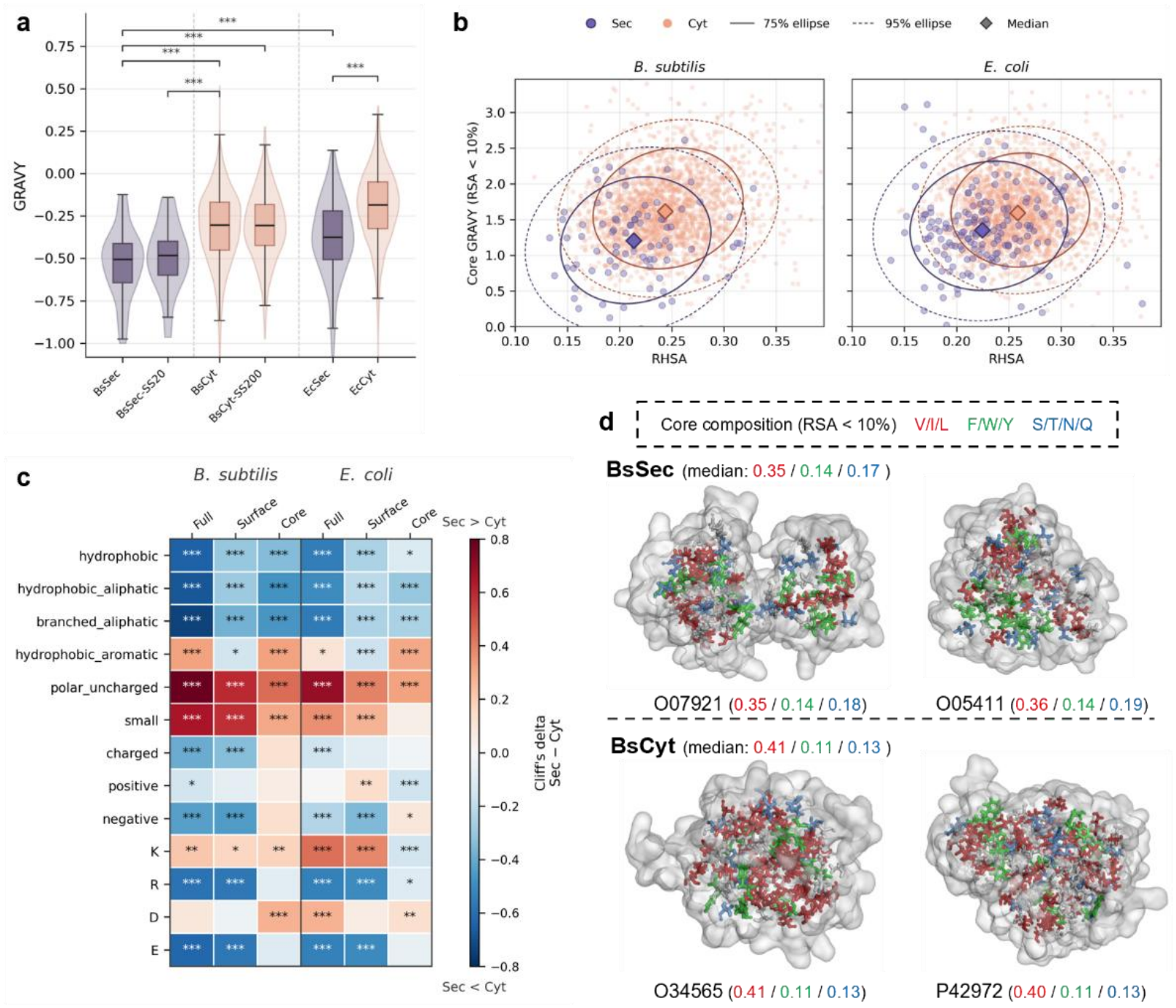
Lower hydrophobicity and distinct amino acid composition in secretory mature domains. (a) Overall sequence hydrophobicity, measured as the grand average of hydropathy (GRAVY). Violin plots show the distributions, and overlaid boxplots indicate the median and interquartile range. Significance labels are based on q values after Benjamini–Hochberg correction (ns, not significant; *q < 0.05; **q < 0.01; ***q < 0.001). (b) Relationship between hydrophobic surface fraction (relative hydrophobic surface area, RHSA) and hydrophobicity of buried core residues (core GRAVY). Points represent individual proteins, diamonds indicate group medians, and solid and dashed ellipses represent 75% and 95% bivariate normal probability ellipses, respectively. (c) Differences between the Sec and Cyt groups in amino acid composition across the full sequence, surface, and core regions. Heatmap colors indicate Cliff’s delta. Positive and negative values indicate higher and lower fractions in Sec relative to Cyt, respectively. Surface and core residues were defined by RSA ≥ 50% and RSA < 10%, respectively. Amino acid classes were defined as follows: hydrophobic, A/V/I/L/M/F/W/Y; hydrophobic aliphatic, A/V/I/L/M; branched aliphatic, V/I/L; hydrophobic aromatic, F/W/Y; polar uncharged, S/T/N/Q; small, A/G/S/T; charged, K/R/D/E; positive, K/R; and negative, D/E. Cell annotations indicate statistical significance after Benjamini–Hochberg correction (*q < 0.05; **q < 0.01; ***q < 0.001). (d) Representative predicted structures of BsSec (top) and BsCyt (bottom), with two examples shown for each group. Core residues are shown as sticks and colored by residue class: V/I/L (red), F/W/Y (green), S/T/N/Q (blue), or others (gray). Colored numbers indicate the corresponding fractions of core residues in the same order. Values below each structure indicate the fractions for the individual protein, whereas group medians are shown above each row.

Comparisons of amino acid composition across the full sequence, surface, and core showed consistently lower fractions of hydrophobic aliphatic residues, particularly branched aliphatic residues, in the Sec groups (Fig. 3c, Fig. S4). In contrast, polar uncharged residues were more abundant in all three regions, whereas small residues were more abundant mainly across the full sequence and at the surface. Hydrophobic aromatic residues, defined as F/W/Y, were also more abundant across the full sequence and in the core. These differences in core amino acid composition are illustrated by representative predicted structures of BsSec and BsCyt proteins (Fig. 3d). Thus, the lower hydrophobicity of the Sec groups was associated with fewer hydrophobic aliphatic residues and relatively more polar uncharged and hydrophobic aromatic residues, rather than a uniform reduction in all hydrophobic residues.

Among charged residues, Arg and Glu were less abundant, whereas Lys tended to be more abundant, consistent with previous reports of Arg avoidance and a relative preference for Lys in Sec substrates (Fig. 3c)[17]. The major compositional differences were retained in the secondary-structure-matched subsets (Fig. S5), indicating that the lower hydrophobicity and distinct amino acid composition of secretory mature domains were not merely consequences of differences in secondary-structure fractions.

### Internal packing was more favorable in secretory mature domains and negatively associated with core branched aliphatic content

Having observed differences in the core amino acid composition of Sec proteins, we next examined the relationship between these compositional differences and geometric packing in the predicted structures.

Comparison of pack scores, a measure of internal packing based on Rosetta PackStat, showed higher values in the Sec groups than in the Cyt groups in both *B. subtilis* and *E. coli* (Fig. 4a). This difference was particularly pronounced in *B. subtilis* and persisted in the secondary-structure-matched subset analyses, indicating that the higher pack scores of the Sec groups could not be explained solely by differences in secondary-structure composition.

**Figure 4:**
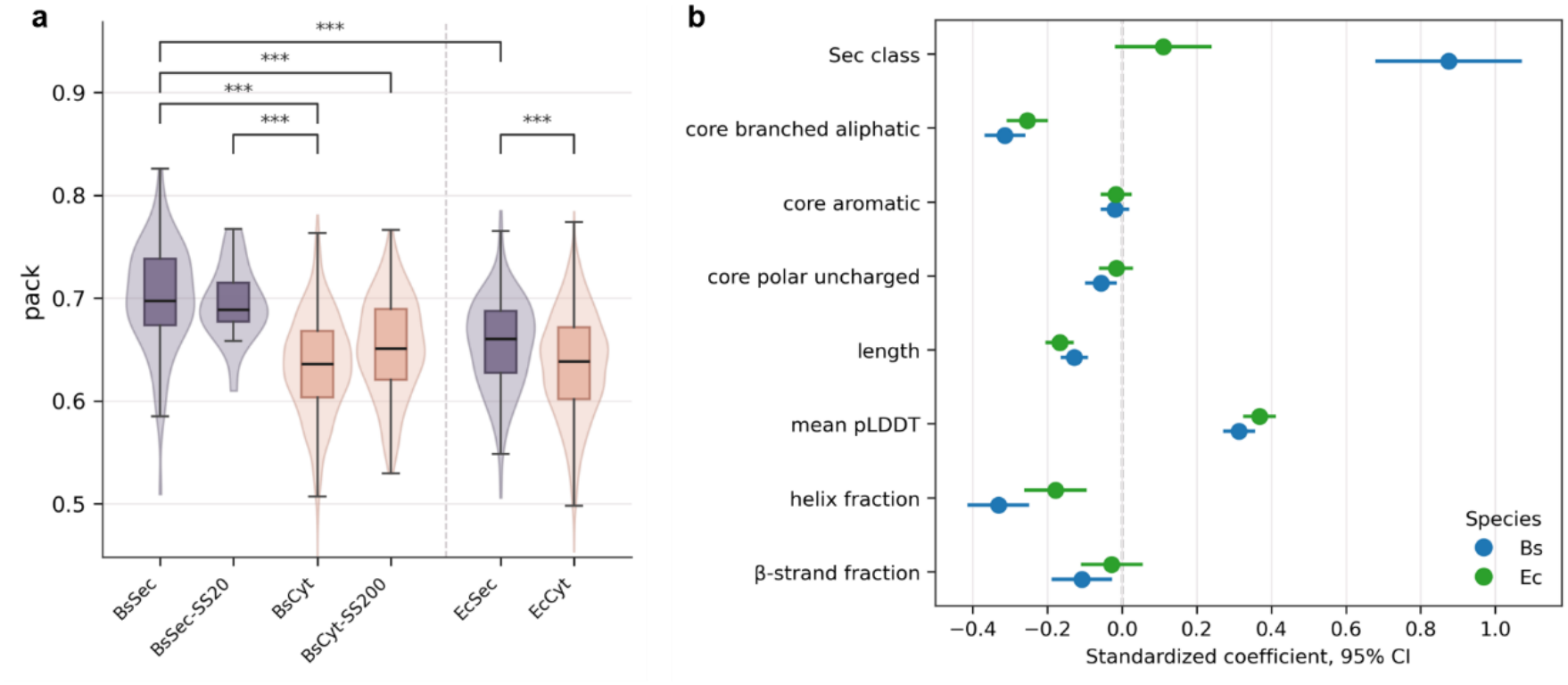
Higher pack scores in secretory mature domains and their negative association with core branched aliphatic content. (a) Distributions of the Rosetta PackStat pack score. Higher scores indicate more favorable geometric packing. Violin plots show the overall distributions, and overlaid boxplots indicate the median and interquartile range. Significance labels are based on q values after Benjamini–Hochberg correction (ns, not significant; *q < 0.05; **q < 0.01; ***q < 0.001). (b) Multivariable regression analysis of pack scores in *B. subtilis* and *E. coli*. Separate models were fitted for each species using standardized pack scores as the response variable. Explanatory variables included Sec/Cyt class, core branched aliphatic fraction, core hydrophobic aromatic fraction, core polar uncharged fraction, sequence length, mean pLDDT, helix fraction, and β-strand fraction. Continuous explanatory variables were standardized. Points indicate regression coefficients, and horizontal bars indicate 95% confidence intervals. Positive coefficients indicate variables associated with higher pack scores.

To investigate whether differences in amino acid composition and structural features could account for the higher pack scores of the Sec groups, we fitted separate multivariable regression models for each species, with pack score as the response variable. The core branched aliphatic fraction was negatively associated with pack score in both species (Fig. 4b). Analyses of individual amino acids showed a particularly clear negative association for the core Leu fraction (Fig. S6). By contrast, the independent associations of the core hydrophobic aromatic and polar uncharged fractions were not consistently strong.

Even after accounting for sequence length, mean pLDDT, helix and β-strand fractions, and major aspects of core composition, Sec class remained clearly positively associated with pack score, particularly in *B. subtilis* (Fig. 4b). This result indicates that the compositional and structural measures analyzed here do not fully explain the higher pack scores of secretory proteins. Holes scores, an alternative measure of internal packing, were also lower in the Sec group of *B. subtilis*, consistent with more favorable packing, whereas no clear group difference was observed in *E. coli* (Fig. S7).

Together, these results indicate that a less hydrophobic core composition, characterized by fewer branched aliphatic residues, coexists with more favorable internal packing in the predicted structures of secretory mature domains.

### Major features of secretory mature domains were shared between the two species but were more pronounced in *B. subtilis*

For many representative features, effect sizes (Cliff’s delta) for differences between the Sec and Cyt groups had the same sign in both species (Fig. 5). These shared features included secondary-structure biases, terminal asymmetry in pLDDT and solvent exposure, lower hydrophobicity, distinct amino acid composition, and higher pack scores. However, absolute effect sizes tended to be larger in *B. subtilis*.

**Figure 5:**
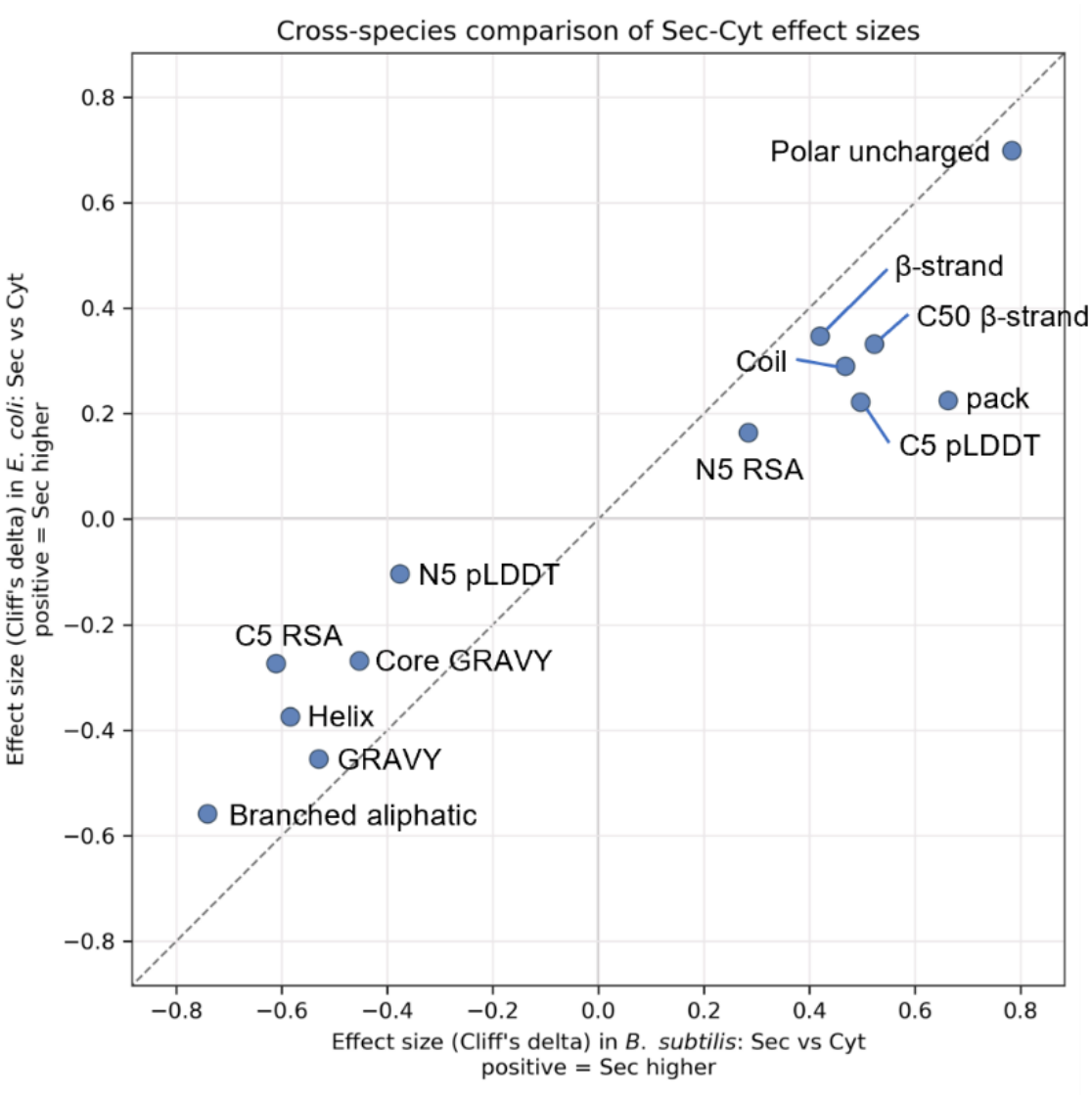
Cross-species comparison of sequence and structural differences between Sec and Cyt. Cliff’s delta values for comparisons between the Sec and Cyt groups in *B. subtilis* (x-axis) and *E. coli* (y-axis). Each point represents one feature. Positive and negative values indicate higher and lower values in Sec relative to Cyt, respectively. The vertical and horizontal lines indicate zero effect, and the dashed diagonal line indicates equal effect sizes in the two species.

### BsCyt candidates with features characteristic of secretory mature domains showed greater potential for secretory expression

We experimentally tested whether the sequence and structural features characteristic of secretory mature domains were associated with suitability for secretory expression and could be used to select candidates with greater secretion potential. Features showing clear differences between the Sec and Cyt groups were organized into seven feature axes, and their shifts toward the Sec profile were integrated into a directional Sec score (Fig. 6a). From BsCyt, we selected 12 Sec-oriented candidates with strongly Sec-like features and 12 Cyt-reference candidates with weakly Sec-like features and profiles close to those typical of the Cyt group. Ten sequences were also randomly selected from BsSec as a reference group.

**Figure 6:**
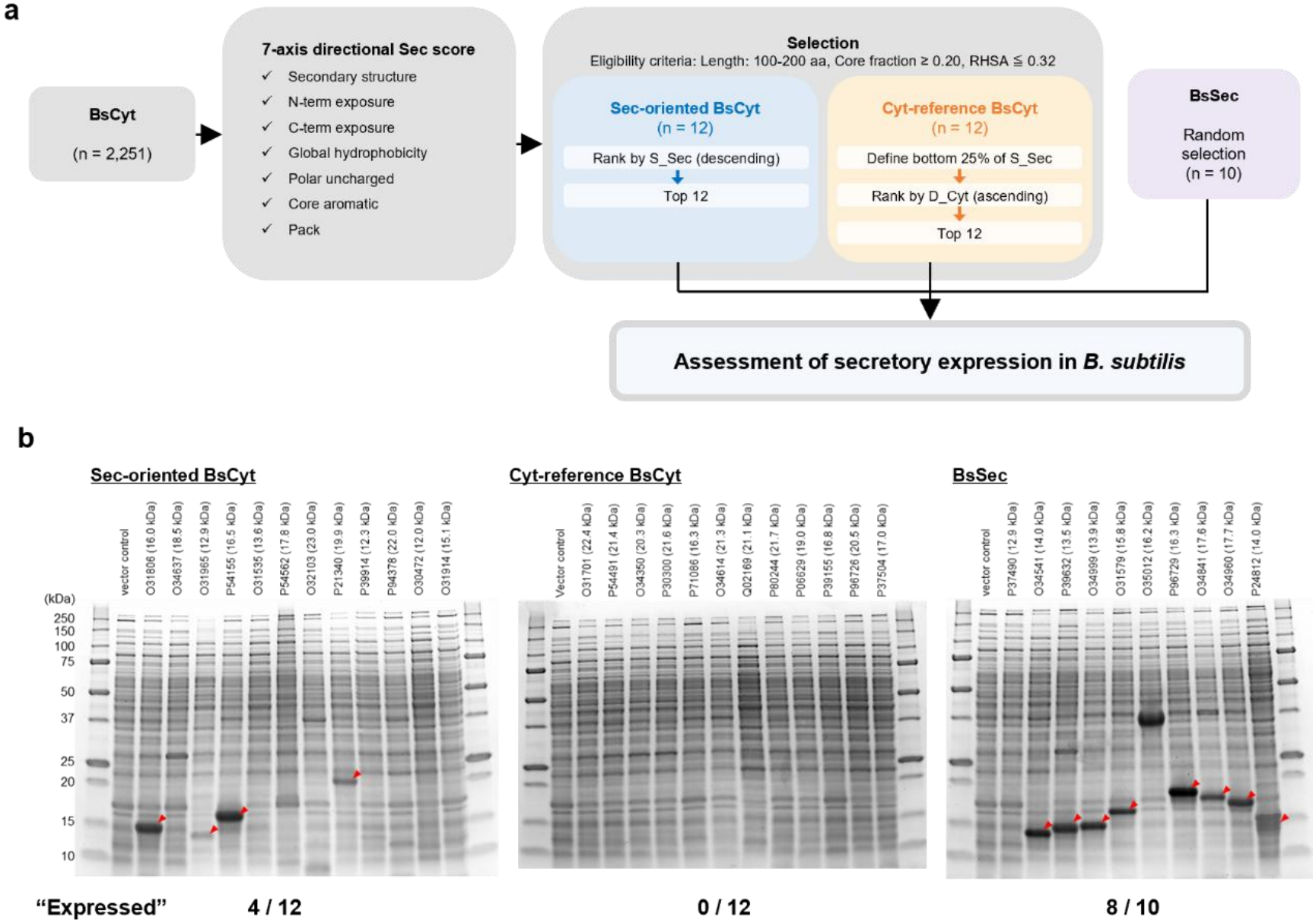
Feature-guided candidate selection and experimental assessment of secretory expression in *B. subtilis*. (a) Workflow for candidate selection and assessment of secretory expression. Seven feature axes were used to select 12 Sec-oriented BsCyt proteins with strong Sec-directional features and 12 Cyt-reference BsCyt proteins with Cyt-like features. Ten BsSec proteins were selected as a reference group. Codon-optimized sequences encoding the selected candidate proteins were expressed using a common signal peptide and expression system in *B. subtilis* Dpr9Δ*sigF*, and culture supernatants were analyzed by CBB-stained SDS-PAGE. (b) CBB-stained SDS-PAGE profiles of culture supernatants for the 12 Sec-oriented BsCyt, 12 Cyt-reference BsCyt, and 10 BsSec expression constructs. Constructs showing a distinct additional band near the predicted molecular weight relative to the empty-vector control were classified as “Expressed”; all other constructs were classified as “Not detected”. Weak increases in band intensity or additional bands that could not be confidently distinguished from the host-cell protein background, as well as additional bands located substantially away from the predicted molecular weight, were classified as “Not detected”. Red arrowheads indicate additional bands in constructs classified as “Expressed”. Predicted molecular weights (kDa) are shown in parentheses next to the protein IDs. Molecular-weight markers are indicated in kDa. O35012 was classified as “Not detected” despite an additional band at approximately 35 kDa because its predicted molecular weight was 16.2 kDa. Numbers below each gel indicate the number of constructs classified as “Expressed” out of the total number tested.

The selected candidate sequences were expressed using a common signal peptide and expression vector in a *B. subtilis* strain deficient in multiple extracellular proteases, and the culture supernatants were analyzed by Coomassie Brilliant Blue (CBB)-stained SDS-PAGE. Outcomes were classified as “Expressed” when a distinct additional band near the predicted molecular weight was observed relative to the empty-vector control and as “Not detected” otherwise. None of the 12 Cyt-reference candidates was classified as “Expressed”, compared with 4 of 12 Sec-oriented candidates and 8 of 10 BsSec reference proteins (Fig. 6b). Although the difference between the two BsCyt candidate groups did not reach statistical significance (two-sided Fisher’s exact test, p = 0.093), the observed outcomes suggest that selection based on Sec-like features may enrich for candidates suitable for secretory expression.

## Discussion

This study identified several characteristic features in mature domains of putative Sec-dependent secretory proteins from *B. subtilis* and *E. coli*, including terminal asymmetry, low hydrophobicity, distinctive core amino acid composition, and favorable internal packing in predicted structures. Compared with previous proteome-wide analyses of *E. coli*[13,14], this study broadens the structural characterization of secretory mature domains and reveals that many of these features are shared between the two species but tend to be more pronounced in the industrial host B. subtilis. In addition, candidate selection and experimental evaluation based on these findings suggest their potential application to secretory protein production.

The lower pLDDT and greater solvent exposure observed near the N-terminus may help prevent the premature formation of stable structures and maintain a state compatible with Sec translocation. Although pLDDT measures the local confidence in predicted structures, low values can sometimes reflect structural flexibility[40,41]. This interpretation is consistent with an experimental comparison of the secretory protein PpiA and cytoplasmic PpiB, which showed that residues involved in an early folding unit near the N-terminus affect both folding rates and secretion efficiency[16]. In contrast, the higher pLDDT and lower solvent exposure observed near the C-terminus suggest an association with the formation and stabilization of the final three-dimensional structure. This terminal asymmetry may reflect distinct requirements for suppressing early structure formation and establishing the final structure at different positions within the mature domain. However, neither pLDDT nor solvent exposure directly measures folding kinetics or structural states during translocation, and the functional significance of these features requires further investigation.

The analyses of core composition and internal packing suggest that lower core hydrophobicity does not necessarily imply poorer geometric packing. Given the major role of hydrophobic interactions in protein folding, lower core hydrophobicity may help suppress premature folding before translocation, whereas favorable internal packing may help maintain the folded structure after translocation. The coexistence of these features may therefore be associated with suitability for secretory expression.

The more pronounced differences between secretory and cytoplasmic proteins in *B. subtilis* may be related to differences in the environments in which proteins function after secretion. Many soluble Sec substrates in *E. coli* reside in the periplasm, which is separated from the extracellular environment by the outer membrane. By contrast, many secretory proteins in *B. subtilis* pass through the cell-wall environment and are released into the extracellular environment, where they function while exposed to fluctuations in environmental conditions and extracellular proteases[18,19]. Thus, in addition to compatibility with membrane translocation, properties related to maintaining structure and function in the extracellular environment may be more strongly reflected in the mature domains of secretory proteins in *B. subtilis*. However, differences in the functional categories and domain architectures represented in the respective Sec groups could also contribute to these interspecies differences.

It remains unclear whether the features identified here are general characteristics of bacterial protein secretion or are specific to the Sec pathway. Whereas the Sec pathway primarily transports unfolded proteins, the twin-arginine translocation (Tat) pathway can transport folded proteins[42]. Accordingly, features such as low hydrophobicity and terminal asymmetry may be less pronounced or may differ in Tat substrates. Comparisons between Sec and Tat substrates that account for protein function and size would help clarify the relationship between these features and the translocation mechanism.

Comparison with previous work revealed an apparent discrepancy in the abundance of aromatic residues. Loos et al. reported that aromatic residues were more abundant in cytoplasmic proteins[14], whereas we found that hydrophobic aromatic residues, defined as Phe, Trp, and Tyr, were more abundant in secretory proteins. However, when His was included in this residue class, the direction of the difference between the Sec and Cyt groups was reversed in *E. coli*. Thus, at least part of the discrepancy between the two studies may be explained by differences in the definition of the residue class.

Several limitations should be considered when interpreting these findings. This study was an observational comparison of naturally occurring protein populations, and neither secondary-structure-matched subsets nor multivariable analyses can completely eliminate biases arising from the representation of functional or structural families. The analyses were also based on predicted monomeric structures and did not account for precursor states, cofactors, or oligomeric states. Furthermore, the identified features represent statistical associations with secretory classification; the causal effects of individual features on secretion have not been established.

Nevertheless, the experimental results obtained using a common expression system support the possibility that the mature-domain features identified here are associated with suitability for secretory expression. The identification of candidates for secretory expression among proteins classified as cytoplasmic in their native context also suggests that these features may serve as criteria for selecting and enriching candidates with greater secretion potential. However, the selected groups were small, and the evaluation was qualitative, relying on CBB-stained SDS-PAGE. The additional bands were not confirmed to correspond to the target proteins, and secreted protein yields were not quantified. Low-abundance products may also have been undetected because of band overlap with host-cell protein bands. These results therefore do not establish causal effects of individual features or the quantitative predictive performance of these features for secretion.

Future studies should identify the target proteins and quantify secreted yields across a more diverse set of sequences to further evaluate the relationship between the identified mature-domain features and suitability for secretory expression. Such validation could extend the utility of these features beyond understanding secretion mechanisms to the selection and design of mature domains suited to heterologous secretory protein production.

## Conclusion

A proteome-wide comparison of *B. subtilis* and *E. coli* revealed that secretory mature domains exhibit β-rich secondary-structure compositions, terminal asymmetry, low hydrophobicity, distinct core amino acid composition, and favorable internal packing in predicted structures. Many of these features were shared between the two species but were more pronounced in *B. subtilis*. Experimental evaluation of cytoplasmic proteins selected on the basis of these mature-domain features further suggested that the identified features are associated with suitability for secretory expression and may serve as criteria for selecting and enriching candidates with greater secretion potential. These findings provide a framework for understanding the contribution of mature-domain properties to bacterial protein secretion and a basis for selecting candidates for secretory production using sequence and structural features.

## List of abbreviations

Cyt: cytoplasmic protein group
Sec: Sec-dependent secretory protein group
BsCyt: *Bacillus subtilis* cytoplasmic protein group
BsSec: *Bacillus subtilis* Sec-dependent secretory protein group EcCyt *Escherichia coli* cytoplasmic protein group
EcSec: *Escherichia coli* Sec-dependent secretory protein group SPI signal peptidase I
SASA: solvent-accessible surface area
GRAVY: grand average of hydropathy
pLDDT: predicted local distance difference test
RHSA: relative hydrophobic surface area
RSA: relative solvent accessibility
CBB: Coomassie brilliant blue
SDS-PAGE: sodium dodecyl sulfate–polyacrylamide gel electrophoresis.

## Declarations

### Ethics approval and consent to participate

Not applicable.

### Consent for publication

Not applicable.

### Availability of data and materials

Protein-level feature data are provided in Additional file 1, and candidate-selection data, construct sequences, and experimental assessment outcomes are provided in Additional file 2. The analyzed protein sequences, predicted structures, and analysis code are available on Zenodo[43].

## Funding

This study was funded by Kao Corporation through a collaborative research agreement with The University of Tokyo. Kao Corporation participated in the research through its employee TH, who is an author of this study.

### Authors’ contributions

TH conceived the study, performed the analyses and experiments, interpreted the results, and drafted the manuscript. KH contributed to protein feature extraction. KT provided scientific guidance throughout the project, particularly on study design, analytical approaches, and interpretation of the results, and advised on the organization of the manuscript. All authors read and approved the final manuscript.

## Acknowledgements

The authors thank Fumikazu Takahashi and Akihito Kawahara of Kao Corporation for their efforts in facilitating the collaborative research between Kao Corporation and The University of Tokyo. The authors also thank Yumiko Anda for her technical assistance with the experimental work.

## Additional files

**Additional file 1 (.xlsx):**

### Supplementary Data 1. Protein features for the proteome-wide analyses

Protein-level features for the 4,712 analyzed sequences and concise feature definitions.

**Additional file 2 (.xlsx):**

### Supplementary Data 2. Candidate-selection scores and experimental assessment outcomes

Candidate IDs, selection ranks, eligibility-related features and scores (seven-axis scores, SSec, DSec and DCyt) are provided for the 24 BsCyt candidates, together with the 10 BsSec reference IDs. Synthetic DNA sequences, amino acid sequences of the selected candidate proteins, and SDS-PAGE calls are provided for all 34 constructs.

**Additional file 3 (.pdf):**

### Supplementary Methods and Tables

This file includes Supplementary experimental procedures and Supplementary Tables S1–S3.

**Additional file 4 (.pdf):**

### Supplementary Figures

Supplementary Figures S1–S7

## References

1. Papanikou E, Karamanou S, Economou A. Bacterial protein secretion through the translocase nanomachine. Nat Rev Microbiol. 2007;5:839–51.

2. Tsirigotaki A, De Geyter J, Šoštarić N, Economou A, Karamanou S. Protein export through the bacterial Sec pathway. Nat Rev Microbiol. 2017;15:21–36.

3. Westers L, Westers H, Quax WJ. *Bacillus subtilis* as cell factory for pharmaceutical proteins: a biotechnological approach to optimize the host organism. Biochim Biophys Acta. 2004;1694:299–310.

4. Fu LL, Xu ZR, Li WF, Shuai JB, Lu P, Hu CX. Protein secretion pathways in *Bacillus subtilis*: implication for optimization of heterologous protein secretion. Biotechnol Adv. 2007;25:1–12.

5. Harwood CR, Cranenburgh R. *Bacillus* protein secretion: an unfolding story. Trends Microbiol. 2008;16:73–9.

6. Hanif MU, Gul R, Hanif MI, Hashmi AA. Heterologous secretory expression and characterization of dimerized bone morphogenetic protein 2 in *Bacillus subtilis*. BioMed Res Int. 2017;2017:9350537.

7. Wu XC, Lee W, Tran L, Wong SL. Engineering a *Bacillus subtilis* expression-secretion system with a strain deficient in six extracellular proteases. J Bacteriol. 1991;173:4952–8.

8. Kodama T, Endo K, Sawada K, Ara K, Ozaki K, Kakeshita H, et al. *Bacillus subtilis* AprX involved in degradation of a heterologous protein during the late stationary growth phase. J Biosci Bioeng. 2007;104:135–43.

9. Kouwen TRHM, Dubois J-YF, Freudl R, Quax WJ, van Dijl JM. Modulation of thiol-disulfide oxidoreductases for increased production of disulfide-bond-containing proteins in *Bacillus subtilis*. Appl Environ Microbiol. 2008;74:7536–45.

10. Wu SC, Ye R, Wu XC, Ng SC, Wong SL. Enhanced secretory production of a single-chain antibody fragment from *Bacillus subtilis* by coproduction of molecular chaperones. J Bacteriol. 1998;180:2830–5.

11. Krüger A, Welsch N, Dürwald A, Brundiek H, Wardenga R, Piascheck H, et al. A host-vector toolbox for improved secretory protein overproduction in *Bacillus subtilis*. Appl Microbiol Biotechnol. 2022;106:5137–51.

12. Bolhuis A, Tjalsma H, Smith HE, De Jong A, Meima R, Venema G, et al. Evaluation of bottlenecks in the late stages of protein secretion in *Bacillus subtilis*. Appl Environ Microbiol. 1999;65:2934–41.

13. Orfanoudaki G, Markaki M, Chatzi K, Tsamardinos I, Economou A. MatureP: prediction of secreted proteins with exclusive information from their mature regions. Sci Rep. 2017;7:3263.

14. Loos MS, Ramakrishnan R, Vranken W, Tsirigotaki A, Tsare E-P, Zorzini V, et al. Structural basis of the subcellular topology landscape of *Escherichia coli*. Front Microbiol. 2019;10:1670.

15. Tsirigotaki A, Chatzi KE, Koukaki M, De Geyter J, Portaliou AG, Orfanoudaki G, et al. Long-lived folding intermediates predominate the targeting-competent secretome. Structure. 2018;26:695–707.e5.

16. Smets D, Tsirigotaki A, Smit JH, Krishnamurthy S, Portaliou AG, Vorobieva A, et al. Evolutionary adaptation of the protein folding pathway for secretability. EMBO J. 2022;41:e111344.

17. Allen WJ, Corey RA, Watkins DW, Oliveira ASF, Hards K, Cook GM, et al. Rate-limiting transport of positively charged arginine residues through the Sec-machinery is integral to the mechanism of protein secretion. elife. 2022;11:e77586.

18. van Wely KH, Swaving J, Freudl R, Driessen AJ. Translocation of proteins across the cell envelope of Gram-positive bacteria. FEMS Microbiol Rev. 2001;25:437–54.

19. Tjalsma H, Antelmann H, Jongbloed JDH, Braun PG, Darmon E, Dorenbos R, et al. Proteomics of protein secretion by *Bacillus subtilis*: separating the “secrets” of the secretome. Microbiol Mol Biol Rev. 2004;68:207–33.

20. UniProt Consortium. UniProt: the universal protein knowledgebase in 2025. Nucleic Acids Res. 2025;53:D609–17.

21. Teufel F, Almagro Armenteros JJ, Johansen AR, Gíslason MH, Pihl SI, Tsirigos KD, et al. SignalP 6.0 predicts all five types of signal peptides using protein language models. Nat Biotechnol. 2022;40:1023–5.

22. Frottin F, Martinez A, Peynot P, Mitra S, Holz RC, Giglione C, et al. The proteomics of N-terminal methionine cleavage. Mol Cell Proteomics. 2006;5:2336–49.

23. Fu L, Niu B, Zhu Z, Wu S, Li W. CD-HIT: accelerated for clustering the next-generation sequencing data. Bioinformatics. 2012;28:3150–2.

24. Hallgren J, Tsirigos KD, Pedersen MD, Almagro Armenteros JJ, Marcatili P, Nielsen H, et al. DeepTMHMM predicts alpha and beta transmembrane proteins using deep neural networks. bioRxiv. 2022;2022.04.08.487609.

25. Mirdita M, Schütze K, Moriwaki Y, Heo L, Ovchinnikov S, Steinegger M. ColabFold: making protein folding accessible to all. Nat Methods. 2022;19:679–82.

26. Jumper J, Evans R, Pritzel A, Green T, Figurnov M, Ronneberger O, et al. Highly accurate protein structure prediction with AlphaFold. nature. 2021;596:583–9.

27. Kabsch W, Sander C. Dictionary of protein secondary structure: pattern recognition of hydrogen-bonded and geometrical features. Biopolym Orig Res Biomol. 1983;22:2577–637.

28. Mitternacht S. FreeSASA: An open source C library for solvent accessible surface area calculations. F1000Research. 2016;5:189.

29. Tien MZ, Meyer AG, Sydykova DK, Spielman SJ, Wilke CO. Maximum allowed solvent accessibilites of residues in proteins. PLOS One. 2013;8:e80635.

30. Kyte J, Doolittle RF. A simple method for displaying the hydropathic character of a protein. J Mol Biol. 1982;157:105–32.

31. Rocklin GJ, Chidyausiku TM, Goreshnik I, Ford A, Houliston S, Lemak A, et al. Global analysis of protein folding using massively parallel design, synthesis, and testing. Science. 2017;357:168–75.

32. Haddox HK. score_monomeric_designs: Computational pipeline for scoring protein designs using a variety of biophysical metrics [Internet]. https://github.com/Haddox/score_monomeric_designs

33. Sheffler W, Baker D. RosettaHoles: rapid assessment of protein core packing for structure prediction, refinement, design, and validation. Protein Sci. 2009;18:229–39.

34. Sheffler W, Baker D. RosettaHoles2: a volumetric packing measure for protein structure refinement and validation. Protein Sci. 2010;19:1991–5.

35. Yu NY, Wagner JR, Laird MR, Melli G, Rey S, Lo R, et al. PSORTb 3.0: improved protein subcellular localization prediction with refined localization subcategories and predictive capabilities for all prokaryotes. Bioinformatics. 2010;26:1608–15.

36. Hioki T, Yamashita D, Tohata M, Endo K, Kawahara A, Okuda M. Heterologous production of active form of beta-lytic protease by *Bacillus subtilis* and improvement of staphylolytic activity by protein engineering. Microb Cell Factories. 2021;20:231.

37. Manabe K, Kageyama Y, Morimoto T, Ozawa T, Sawada K, Endo K, et al. Combined effect of improved cell yield and increased specific productivity enhances recombinant enzyme production in genome-reduced *Bacillus subtilis* strain MGB874. Appl Environ Microbiol. 2011;77:8370–81.

38. Chang S, Cohen SN. High frequency transformation of *Bacillus subtilis* protoplasts by plasmid DNA. Mol Gen Genet. 1979;168:111–5.

39. Laemmli UK. Cleavage of structural proteins during the assembly of the head of bacteriophage T4. Nature. 1970;227:680–5.

40. Tunyasuvunakool K, Adler J, Wu Z, Green T, Zielinski M, Žídek A, et al. Highly accurate protein structure prediction for the human proteome. Nature. 2021;596:590–6.

41. Vander Meersche Y, Diharce J, Gelly J-C, Galochkina T. Flexibility or uncertainty? A critical assessment of AlphaFold 2 pLDDT. Structure. 2025;33:2157–2163.e2.

42. Palmer T, Berks BC. The twin-arginine translocation (Tat) protein export pathway. Nat Rev Microbiol. 2012;10:483–96.

43. Hioki T, Haga K, Tsuboyama K. Data and analysis code for “Proteome-wide analysis identifies protein sequence and structural features associated with protein secretion” [Internet]. Zenodo; 2026. 10.5281/zenodo.24549400

