## Supplementary Methods and Tables for "Proteome-wide analysis identifies protein sequence and structural features associated with protein secretion"

### Bacterial strains, plasmids, primers, and culture media

The bacterial strains, plasmids, and primers used in this study are listed in Supplementary Tables S1, S2, and S3, respectively. For plasmid preparation, *E. coli* DH5α (Nippon Gene) was cultured in LB Lennox medium (1% tryptone, 0.5% yeast extract, and 0.5% NaCl) supplemented with 100 μg/mL ampicillin. *B. subtilis* strains were cultured in LB medium or 2×L-Mal medium (2% tryptone, 1% yeast extract, 1% NaCl, 7.5% maltose, and 7.5 μg/mL $MnSO_4$). Spectinomycin was added at 100 μg/mL when required, and 1.5% agar was added to LB medium to prepare solid medium.

### Supplementary Table S1. Strains used in this study.

| Strain | Relevant genotype or description | Source |
| --- | --- | --- |
| *B. subtilis* 168 | *trpC2* | Kunst et al. (1997) |
| *B. subtilis* Dpr9 | *trpC2* Δ*epr* Δ*wprA* Δ*mpr* Δ*nprB* Δ*bpr* Δ*nprE* Δ*vpr* Δ*aprE* Δ*aprX* | Hioki et al. (2021) |
| *B. subtilis* Dpr9Δ*sigF* | *trpC2* Δ*epr* Δ*wprA* Δ*mpr* Δ*nprB* Δ*bpr* Δ*nprE* Δ*vpr* Δ*aprE* Δ*aprX* Δ*sigF*::*spc* | This study |
| *E. coli* DH5α | Host for plasmid preparation | Nippon Gene |

### Supplementary Table S2. Plasmids used in this study.

| Plasmid | Relevant description | Source |
| --- | --- | --- |
| pHY300PLK | *E. coli*/*B. subtilis* shuttle vector; *amp* and *tet* | TaKaRa |
| pHY-BLP02 | pHY300PLK carrying *blp* fused to the *egl-237* promoter and signal sequence | Hioki et al. (2021) |
| pHY egl237sig-BLP | pHY300PLK carrying *blp* fused to the *spoVG* promoter and *egl-237* signal sequence; consensus Shine–Dalgarno sequence | This study |
| pDG1727 | Template for the *spc* resistance cassette | Guérout-Fleury et al. (1995) |

### Supplementary Table S3. Primers used in this study.

| Primer | Sequence (5′–3′) |
| --- | --- |
| sigF_up_fw | TTCCTGCCAGTTTAAACATATTTGTCG |
| sigF_up_rv/spc | TAATGGGTGCTTTAGTTGTGCAAAAGCGTGGTAATTTATGG |
| sigF_dw_fw/spc | CTGCCCCGTTAGTTGAAGGTCTCTTGCCTGCTGGTC |
| sigF_dw_rv | GCACGTATGAAGATTATCTGCGTG |
| spc_fw | CAACTAAAGCACCCATTAGATCGATTTTCGTTCGTG |
| spc_rv | CTTCAACTAACGGGGCAGCATATGCAAGGGTTTATTG |
| Ts237_fw | TAATCTATTAAACTAGTTATAGGGTTATCTAAAGG |
| s237sig_rv | TGCTGCAAGAGCTGCCGGAA |
| egl237sig_fw | ATGTTAAGAAAGAAAACAAAGCAGTTGATTTCTTCC |
| pHY_up_rv | GGATCCCCGGGAATTCCTGTTATAAAAAAAGG |
| PspoVG_fw | AATTCCCGGGGATCCTAAGAAAAGTGATTCTGGGAGAGC |
| PspoVGcSD_rv | TTTCTTTCTTAACATAGTAGTTCACCTCCTTTTCCCTA |

### Construction of the Dpr9Δ*sigF* strain

The *sigF* gene of strain Dpr9 was replaced with the spectinomycin-resistance cassette (*spc*). Using chromosomal DNA from *B. subtilis* strain 168 as the template, the region upstream of *sigF* (fragment 1) was amplified with primers sigF_up_fw and sigF_up_rv/spc, and the downstream region (fragment 2) was amplified with primers sigF_dw_fw/spc and sigF_dw_rv. Fragment 3, containing *spc*, was amplified from pDG1727 with primers spc_fw and spc_rv. A mixture of fragments 1–3 was used as the template for PCR with primers sigF_up_fw and sigF_dw_rv to generate the replacement fragment. This fragment was introduced into Dpr9 according to the method of Young and Spizizen (1963). Spectinomycin-resistant transformants were selected, and correct disruption of *sigF* was confirmed by sequencing.

### Construction of expression plasmids

A vector fragment containing the *egl-237* secretion signal was amplified from pHY-BLP02 (Hioki et al., 2021) using primers egl237sig_fw and pHY_up_rv. A fragment containing the *spoVG* promoter was amplified from chromosomal DNA of *B. subtilis* strain 168 using primers PspoVG_fw and PspoVGcSD_rv. During amplification, mutations were introduced to convert the Shine–Dalgarno sequence to a consensus sequence to enhance expression. The two fragments were assembled using NEBuilder to generate pHY egl237sig-BLP.

For BsSec candidates, the native signal peptides were excluded, whereas for BsCyt candidates, the initiator methionines were removed where excision was predicted. The corresponding coding sequences were codon-optimized for *B. subtilis* using the IDT service and synthesized as eBlocks. A vector fragment containing the *spoVG* promoter and *egl-237* secretion signal was amplified from pHY egl237sig-BLP using primers Ts237_fw and s237sig_rv. The vector fragment was assembled with each synthetic gene fragment using NEBuilder to generate the individual expression plasmids. The synthetic DNA sequences are provided in Supplementary Data 2.

### References


Kunst F, Ogasawara N, Moszer I, Albertini AM, Alloni G, Azevedo V, et al. The complete genome sequence of the gram-positive bacterium *Bacillus subtilis*. Nature. 1997;390:249–56.

Hioki T, Yamashita D, Tohata M, Endo K, Kawahara A, Okuda M. Heterologous production of active form of beta-lytic protease by *Bacillus subtilis* and improvement of staphylolytic activity by protein engineering. Microb Cell Factories. 2021;20:231.

Guérout-Fleury AM, Shazand K, Frandsen N, Stragier P. Antibiotic-resistance cassettes for *Bacillus subtilis*. Gene. 1995;167:335–6.

Young FE, Spizizen J. Incorporation of deoxyribonucleic acid in the *Bacillus subtilis* transformation system. J Bacteriol. 1963;86:392–400.
