## Supplementary Figures for "Proteome-wide analysis identifies protein sequence and structural features associated with protein secretion"

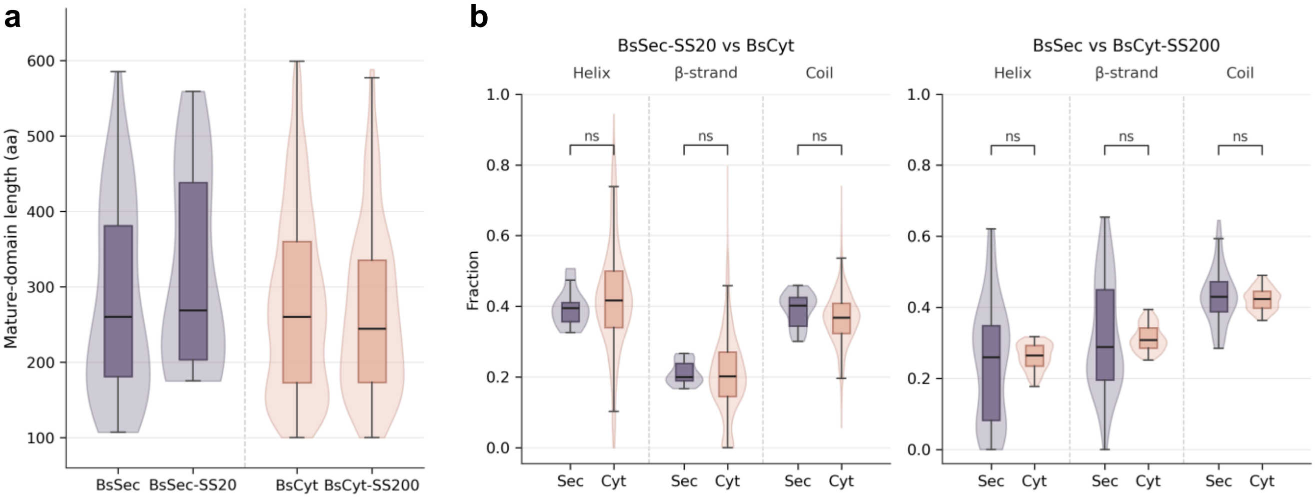


**Figure S1: Length and secondary-structure composition of the *B. subtilis* secondary-structure-matched subsets**
(a) Sequence length distributions for BsSec, BsSec-SS20, BsCyt, and BsCyt-SS200. Violin plots show the distributions, with overlaid boxplots indicating the median and interquartile range. (b) Helix, β-strand, and coil fractions across the full sequence, comparing BsSec-SS20 with BsCyt and BsSec with BsCyt-SS200. Significance labels are based on q values after Benjamini–Hochberg correction (ns, not significant; $*q < 0.05$; $**q < 0.01$; $***q < 0.001$).

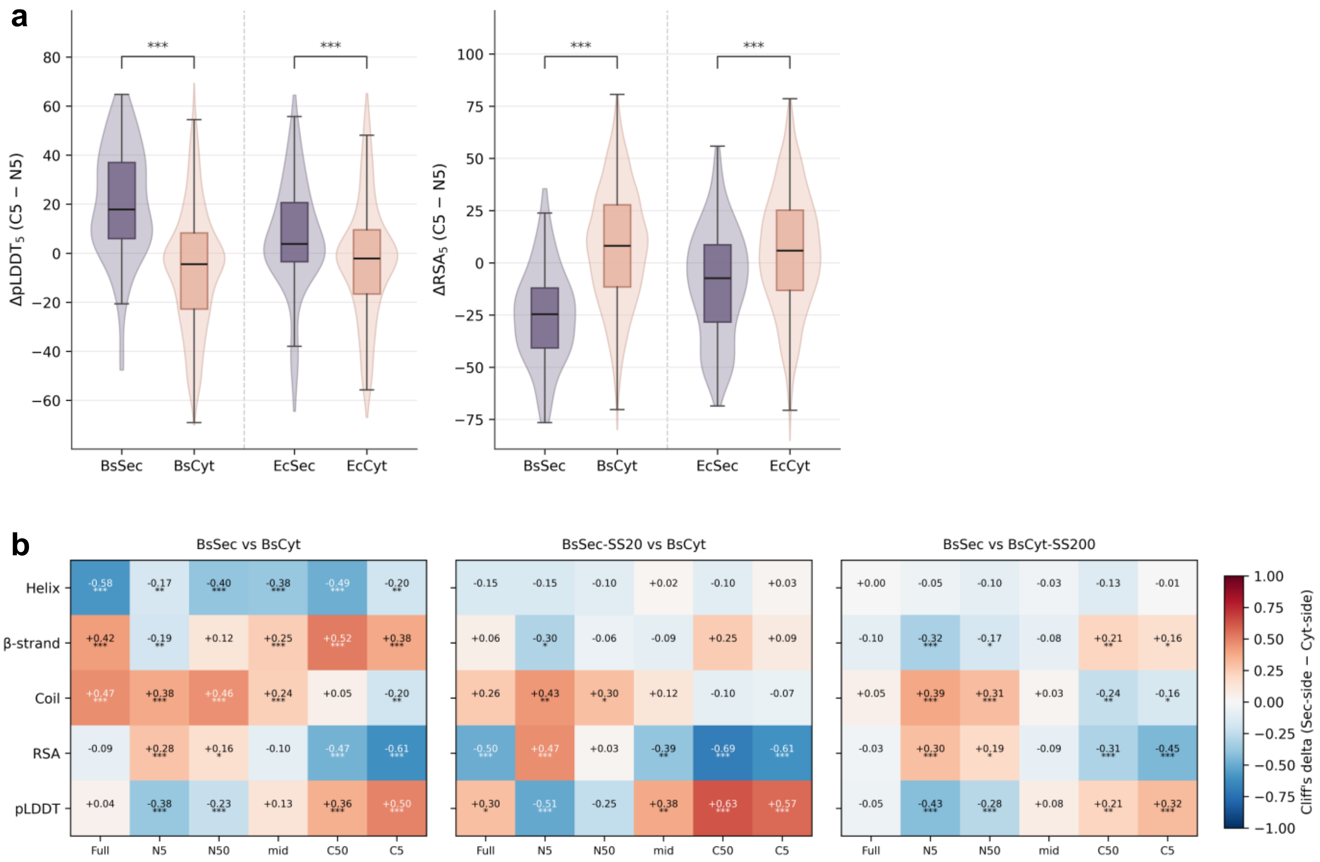



**Figure S2: Terminal asymmetry and regional structural features of secretory mature domains**

(a) Within-protein differences between the C-terminal and N-terminal five residues for mean pLDDT ($\Delta pLDDT_5$ = C5 − N5) and mean RSA ($\Delta RSA_5$ = C5 − N5) in BsSec, BsCyt, EcSec, and EcCyt. Violin plots show the distributions, with overlaid boxplots indicating the median and interquartile range. Significance labels are based on q values after Benjamini–Hochberg correction (ns, not significant; *$q < 0.05$; **$q < 0.01$; ***$q < 0.001$). (b) Heatmaps show effect sizes (Cliff’s delta) for the regional features in Fig. 2 for BsSec versus BsCyt, BsSec-SS20 versus BsCyt, and BsSec versus BsCyt-SS200. Full, N5, N50, mid, C50, and C5 denote the full sequence and the indicated terminal or central regions. Red and blue indicate higher and lower values, respectively, in the first group relative to the second group in each comparison. Cell annotations indicate Cliff’s delta and statistical significance after Benjamini–Hochberg correction.

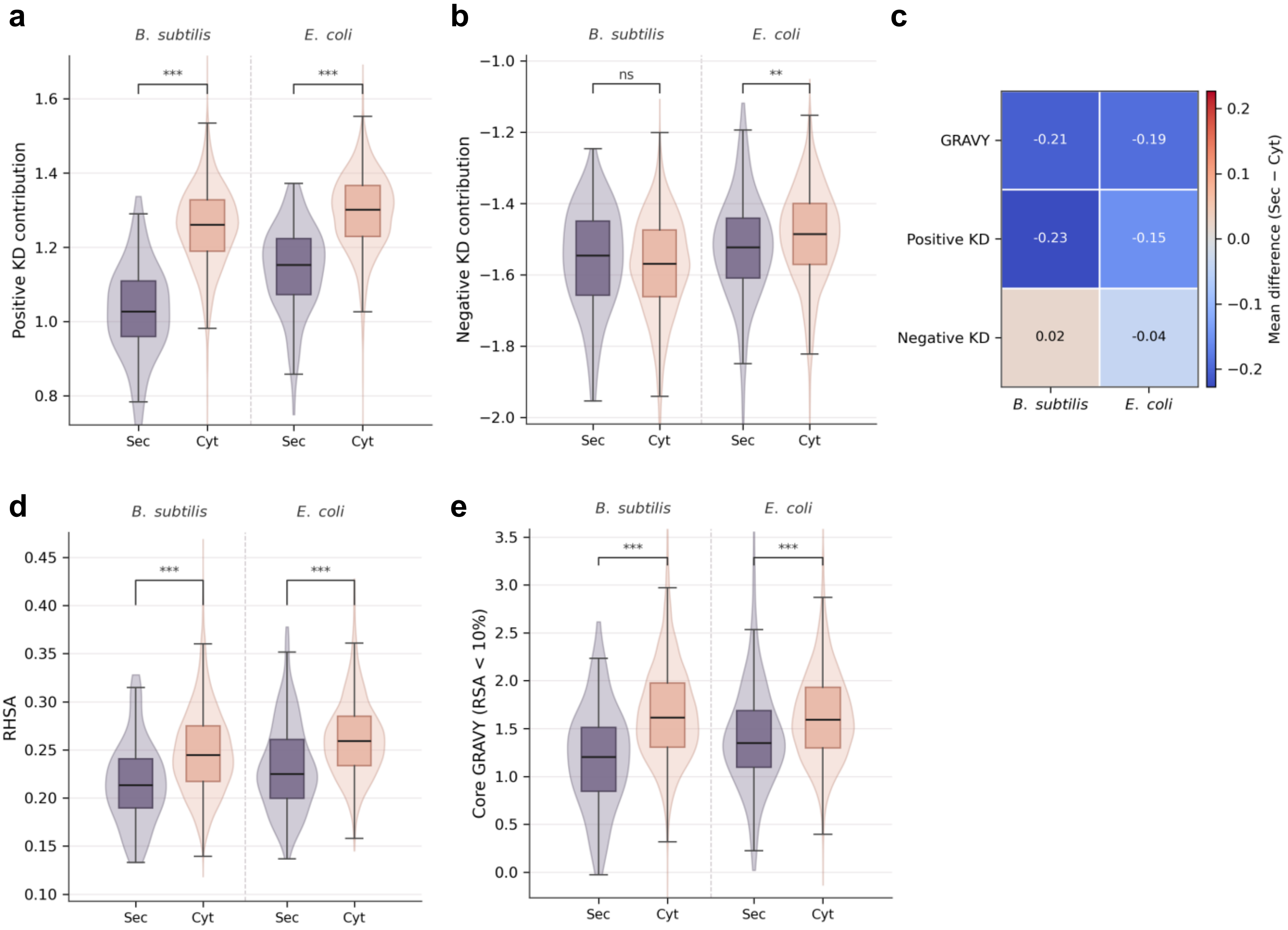


**Figure S3: Hydrophobicity-related features in secretory and cytoplasmic proteins**
(a, b) Positive and negative Kyte–Doolittle contributions, respectively. (c) Differences in mean Kyte–Doolittle contributions between Sec and Cyt groups (Sec − Cyt). (d) RHSA. (e) Core GRAVY. Distributions in (a), (b), (d), and (e) are shown as violin plots with overlaid boxplots. Significance labels are based on q values after Benjamini–Hochberg correction (ns, not significant; *$q < 0.05$; **$q < 0.01$; ***$q < 0.001$).

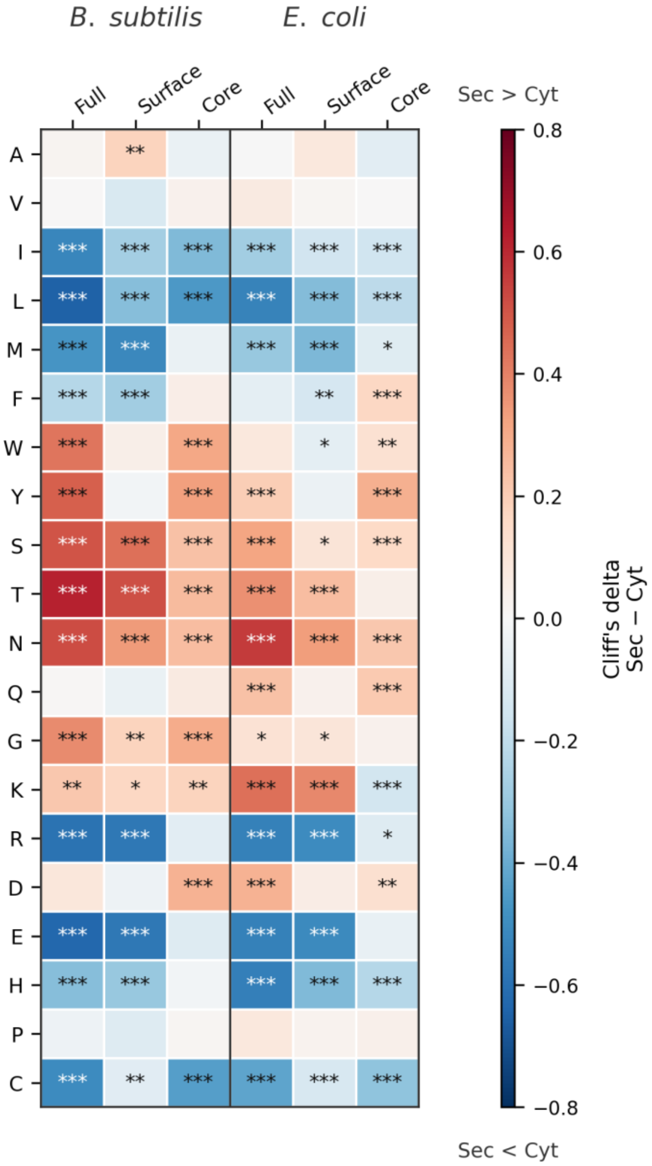


**Figure S4: Differences in individual amino acid fractions between secretory and cytoplasmic proteins**
Differences between the Sec and Cyt groups in individual amino acid fractions across the full sequence, surface, and core regions in *B. subtilis* and *E. coli*. Heatmap colors indicate Cliff’s delta. Positive and negative values indicate higher and lower fractions in Sec relative to Cyt, respectively. Cell annotations indicate statistical significance after Benjamini–Hochberg correction.

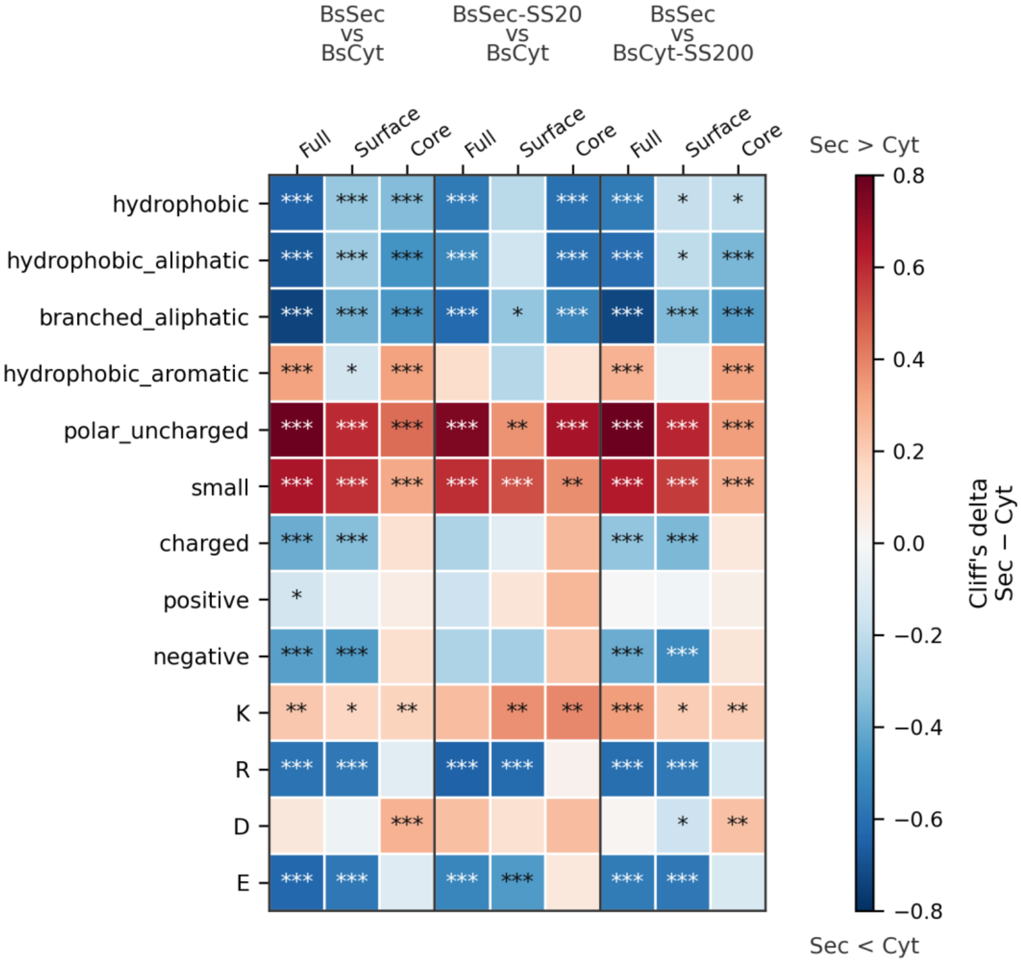


**Figure S5: Amino acid composition differences in *B. subtilis* secondary-structure-matched subset analyses**

Differences in the fractions of amino acid classes and individual amino acids across the full sequence, surface, and core regions for BsSec versus BsCyt, BsSec-SS20 versus BsCyt, and BsSec versus BsCyt-SS200. Heatmap colors indicate Cliff’s delta. Positive and negative values indicate higher and lower fractions, respectively, in the first group relative to the second group in each comparison. Cell annotations indicate statistical significance after Benjamini–Hochberg correction.

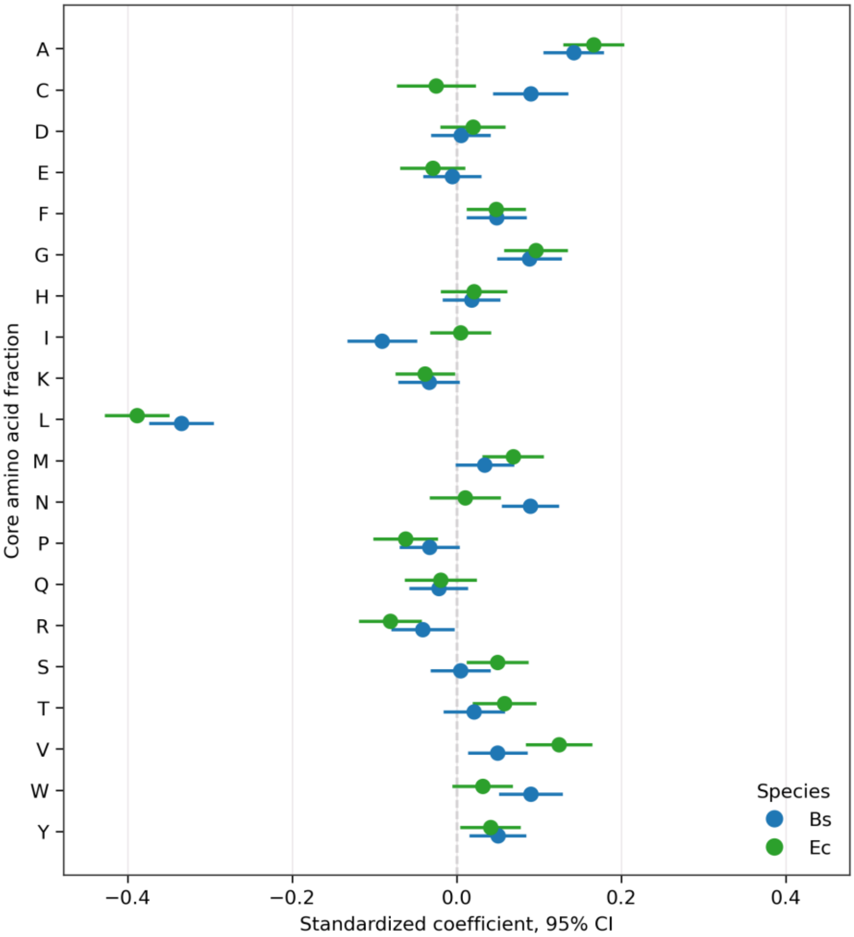


**Figure S6: Association between individual core amino-acid fractions and pack scores**
Separate multivariable regression models were fitted for each core amino acid in *B. subtilis* and *E. coli*, adjusting for Sec/Cyt class, sequence length, mean pLDDT, helix fraction, and β-strand fraction. Continuous variables were standardized. Points indicate regression coefficients for the core amino-acid fraction, and horizontal bars indicate 95% confidence intervals. Positive coefficients indicate association with higher pack scores.

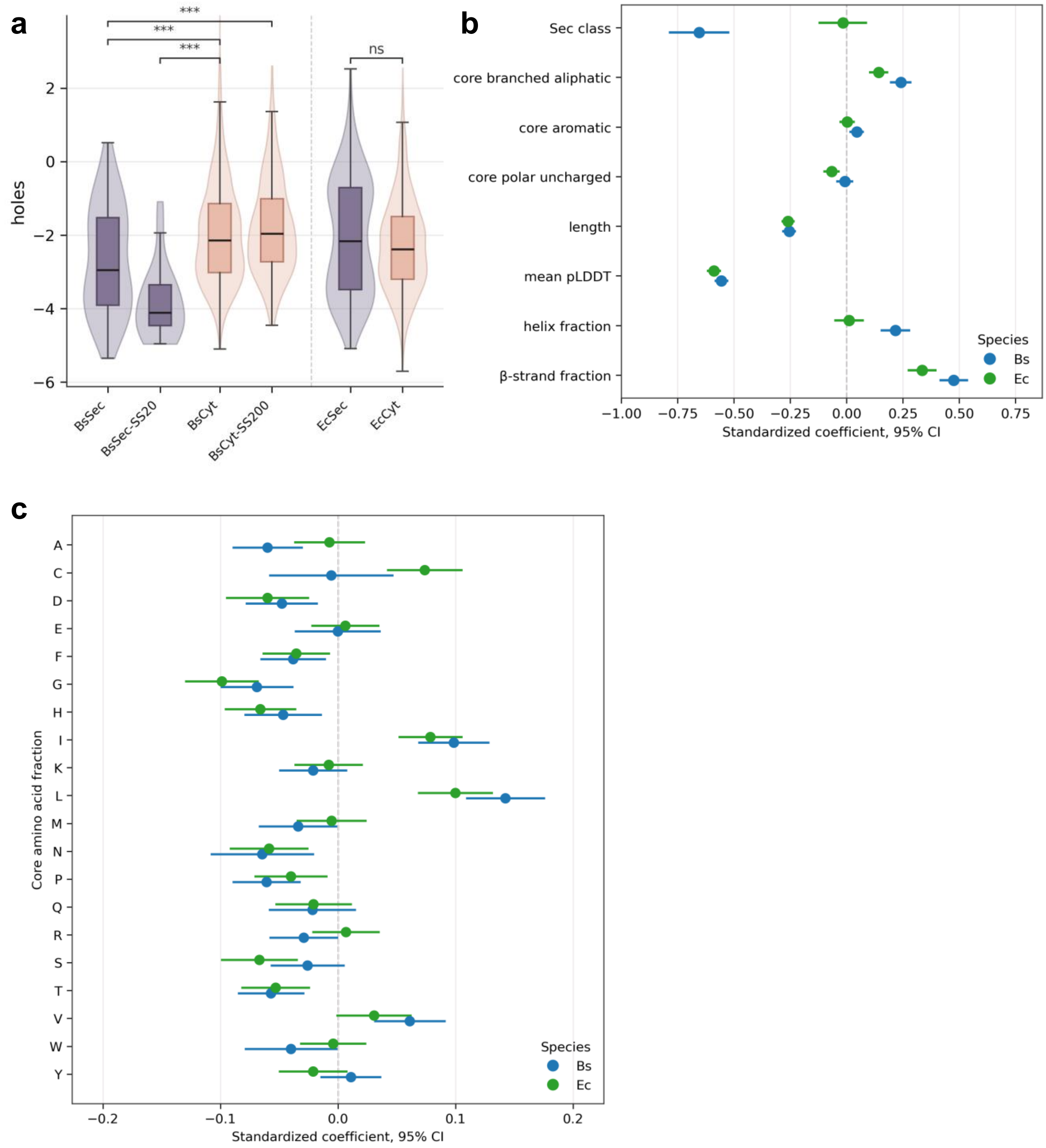


**Figure S7: Analysis of Rosetta holes scores in secretory and cytoplasmic proteins**
(a) Holes score distributions for the full and secondary-structure-matched datasets. Violin plots show the distributions, with overlaid boxplots indicating the median and interquartile range. Significance labels are based on q values after Benjamini–Hochberg correction (ns, not significant; $*q < 0.05$; $**q < 0.01$; $***q < 0.001$). (b) Multivariable regression analysis of holes scores using Sec/Cyt class, core branched aliphatic, hydrophobic aromatic, and polar uncharged fractions, sequence length, mean pLDDT, helix fraction, and β-strand fraction. (c) Regression analysis of individual core amino-acid fractions, adjusted for Sec/Cyt class, sequence length, mean pLDDT, helix fraction, and β-strand fraction. Points indicate regression coefficients, and horizontal bars indicate 95% confidence intervals. Higher holes scores indicate greater internal voids or underpacking.
